# Two-photon bidirectional optogenetic stimulation and recording at cellular resolution in the dorsal root ganglion

**DOI:** 10.64898/2026.12.01.770598

**Authors:** Michael O’Donnell, Gregory L. Futia, Tarah Welton, Diego Restrepo, Arjun Fontaine, John H. Caldwell, Richard ff. Weir, Emily A. Gibson

**Affiliations:** Biomedical Engineering Department, University of Colorado Denver, Anschutz Medical Campus, Aurora, CO, 80045 USA; Department of Physiology and Biophysics, Renaissance School of Medicine, Stony Brook University, Stony Brook, NY 11794 USA; Department of Cell and Developmental Biology, University of Colorado Anschutz Medical Campus, Aurora, CO, 80045 USA; Rocky Mountain Regional VA Medical Center, Aurora, CO 80045, USA

**Keywords:** dorsal root ganglion, peripheral nervous system, neuromodulation, optogenetics, multiphoton microscopy, calcium imaging, neural interface

## Abstract

**Significance:** Optical imaging of dorsal root ganglion (DRG) neurons enables population-level observation of peripheral sensory activity. Optogenetics allows manipulation of neural activity with light but existing approaches in the peripheral nervous system typically use uniform light illumination and cannot activate individual neurons or neuronal ensembles. Two-photon (2P) holography allows precise spatial control of light illumination to target individual neurons for stimulation and has been used in studying circuits in the central nervous system. Extending these capabilities to the DRG would provide a critical tool for interrogating peripheral sensory processing.

**Aim:** The aim of this study is to demonstrate targeted two-photon photostimulation for optogenetic activation of individual neurons in the DRG in combination with 2P imaging of calcium activity, for an all-optical bidirectional read-in/read-out interface in the periphery.

**Approach:** Holographic two-photon photostimulation with simultaneous calcium imaging was applied in an ex vivo murine DRG preparation expressing virally-delivered ChRmine and GCaMP8s in neurons. Targeted photostimulation was delivered to selected neurons while concurrent fluorescence imaging recorded evoked activity at cellular resolution.

**Results:** Two-photon holographic optogenetic photostimulation elicited reproducible calcium responses in individually-targeted DRG neurons that were simultaneously recorded. Stimulation of individual neurons showed minimal off-target activity, verifying spatial confinement. Combined optogenetic stimulation and recording at depths up to 105 microns were achieved in the intact DRG.

**Conclusions:** This work demonstrates, for the first time, two-photon optogenetic stimulation at cellular resolution and concurrent recording in the DRG using an ex vivo preparation, establishing a foundation for causal interrogation of peripheral sensory circuits for future integration with existing in vivo DRG imaging approaches.

## 1 Introduction

The dorsal root ganglion (DRG) contains the collation of primary sensory neuron cell bodies prior to entering the central nervous system. DRG neurons are pseudounipolar in shape, with one axonal branch extending to the periphery and the other extending to the spinal cord, transmitting sensory signals from peripheral nerve endings to the primary site of somatosensory integration in the dorsal horn (1-3). DRG neurons are highly heterogeneous in size, molecular identity, and functional modality, and they actively shape sensory signals before central transmission (4, 5). Despite their central role in peripheral sensory processing, how populations of DRG neurons organize, interact, and transmit information is not well understood.

Two-photon microscopy has enabled functional readout of large populations of DRG neurons using genetically encoded calcium indicators (GECIs). Both in vivo and ex vivo calcium imaging studies have revealed ensemble-level activity patterns in response to mechanical, thermal, and visceral stimuli (6, 7), providing unprecedented access to peripheral sensory dynamics. These approaches have established the feasibility of optical readout in the DRG and have significantly expanded experimental access to sensory ganglia; however, existing methods using two-photon excitation have only measured neural activity in the DRG, relying on external perturbations to evoke activity and lacking the ability to directly manipulate identified neurons or neuronal ensembles.

Optogenetics allows manipulation of neural activity with light but existing approaches in the peripheral nervous system typically use uniform light illumination and cannot activate individual cells. Two-photon (2P) holography allows precise spatial control of light illumination to target individual neurons for optogenetic stimulation and has been used in studying circuits in the central nervous system (8, 9). Using two-photon excitation, holography provides cell-specific, spatially and temporally precise, patterned photostimulation and can be combined with two-photon imaging at a different wavelength for simultaneously recording neural activity. While such methodologies are well established in the brain, these techniques have not previously been demonstrated in the periphery.

Here, we demonstrate bidirectional two-photon all-optical recording and optogenetic stimulation at cellular resolution in the dorsal root ganglion in an ex vivo preparation. In this work, bidirectional refers to the ability to both record (read-out) and stimulate (read-in) neural activity. By applying established two-photon imaging and holographic photostimulation techniques to the DRG, we enable direct manipulation and simultaneous recording of identified neurons within the same preparation. This work establishes a foundational capability for bidirectional optical control which allows causal interrogation of peripheral sensory circuits and provides a future platform that could be integrated in vivo in the DRG for functional studies.

## 2 Materials and Methods

### 2.1 Animals

Adult male and female C57Bl/6J mice were used. The age of the mice at the time of viral injection was between 12-20 weeks. C57Bl/6J mice were ordered from Jackson laboratory or bred in-house. All animal experiments were conducted according to the NIH guidelines for animal research and were approved by the Institutional Animal Care and Use Committee at the University of Colorado Anschutz Medical Campus.

### 2.2 Viral Expression

AAV9-hSyn-ChRmine-mScarlet-WPRE (10^12^ GC/mL, hereafter called ChRmine) and AAV9-syn-jGCaMP8s-WPRE (10^13^ GC/mL, hereafter called GCaMP) were acquired from AddGene. A cocktail virus was created, consisting of 2:1 parts GCaMP:ChRmine, and injected into the DRG of C57Bl/6J mice following a previously published methodology (10).

### 2.3 Immunohistochemical Analysis

DRGs were excised and optically cleared following a previously published protocol (11). Following optical clearing, DRGs were washed free-floating for 1 day in phosphate buffered saline with Triton (PBST), and then placed, free-floating, into primary antibodies (Goat anti-GFP, 1:250, Abcam (AB6673-1001); Guinea Pig anti-RFP, 1:100, Synaptic Systems (390004)) for 5 days. Tissue was then washed in PBST for 1 day and placed into appropriate secondary antibodies (Alexa-647 donkey anti-goat, 1:250, Invitrogen (A-21447); Alexa-488 donkey anti-guinea pig, 1:250, Jackson ImmunoResearch (706-545-148)) for 2 days. Tissue was then washed in PBST a final time for 1 day and finally washed in 0.05M phosphate buffer (PB) for 1 day before being mounted in VectaShield antifade mounting media (Vector Laboratories (H-1000-10)) on microscope slides with 240 µm spacers. Images were acquired using either a 10× air or 20× oil objective on a laser-scanning confocal microscope platform (Leica Stellaris 5).

### 2.4 Optical Setup

A schematic of the optical system is shown in Supplemental Fig. 1. Two-photon imaging was performed using a Ti:sapphire laser (Spectra-Physics Mai Tai HP Deepsee, 80 MHz repetition rate, ∼80 fs pulse width, tuned to 920 nm). The beam was expanded by ∼2× and directed into the galvanometric scan unit of an upright movable objective microscope (Sutter Instruments) and focused onto the sample using a Nikon 16/0.8 NA objective (N16XLWD-PF Thorlabs).

Photostimulation was performed using a pulsed Ytterbium laser (Spectra-Physics Spirit-60, 1030 nm, ∼280 fs pulse width, 1 MHz repetition rate). The photostimulation beam was expanded and patterned using a phase-only spatial light modulator (SLM; Hamamatsu) integrated within a Phasor holographic module (Intelligent Imaging Innovations). The patterned beam was relayed through a series of telescopes (net magnification ∼1×) to the back focal plane of the microscope tube lens, where it was combined with the scanned imaging path using a polarizing beam splitter and delivered to the sample.

### 2.5 Ex vivo DRG Stimulation

Animals were euthanized either by anesthetic overdose followed by cervical dislocation, or by pentobarbital overdose followed by perfusion with mouse saline (in mM: 126 NaCl, 3 KCl, 2 CaCl_2_, 1 MgCl_2_, 10 MOPS Buffer pH 7.25, 30 glucose). Spinal columns were then dissected, bisected along the lateral midline, and spinal cord removed according to previously published methodology (10). Injected (L3/L4) DRGs were excised and placed in mouse saline for the duration of the experiment. Two animals were used for the *ex vivo* stimulation experiments. Two DRGs (L3/L4) were excised from each animal.

DRGs were transferred to a custom imaging chamber (Supplemental Figure 2) and secured with a tissue harp. The bath consisted of room temperature mouse saline (22 °C), with no additional oxygenation or perfusion. Time between excision and initial recording of the first DRG was limited to 20 minutes. If two DRGs were evaluated, recording of the first was limited to 2 hours. The bath solution was exchanged between ganglia. GCaMP expression was confirmed using electrical stimulation (80 Hz, 5 ms pulse width, 20 V, 1 s duration). ChRmine-expressing cells were identified via two-photon imaging of the mScarlet tag at 1030 nm excitation (Fig. 2i).

Two-photon calcium imaging was performed at 920 nm excitation with a frame rate of 3.4 Hz. Regions of interest (ROIs) corresponding to individual neuronal somata were manually defined as elliptical regions with major axes ranging from 17–20 μm and minor axes ranging from 12–15 μm (total area ∼187–207 μm^2^). Targeted photostimulation was performed using holographic two-photon excitation at 1030 nm, delivering 5 ms pulses at 3.4 Hz for a total of 6 pulses. Average laser power ranged from 5 to 20 mW (unmodulated), corresponding to an effective power of 85– 340 μW at the 1.7% duty cycle. The stimulation sequence consisted of simultaneous activation of all targeted neurons (red bars in Fig. 2b,f), followed by sequential stimulation of individual neurons (black bars in Fig. 2b,f).

### 2.6 Analysis

Imaging and photostimulation parameters, including stimulation timing and target coordinates, were exported from SlideBook (Intelligent Imaging Innovations, Inc.). Average fluorescence intensity time series were extracted from predefined regions of interest (ROIs) using FIJI (ImageJ). The resulting data were processed in MATLAB using custom analysis code to compute ΔF/F and generate time-series traces (Fig. 2b,f). Peak ΔF/F responses were quantified within a 5 s window following each stimulation event and averaged across trials for each ROI to construct the cross-stimulation matrix (Fig. 2c,g). The same analysis pipeline was used to quantify peak ΔF/F responses as a function of distance from the targeted ROI, which were binned to generate the distance-dependent response distribution (Fig. 2d,h).

## 3 Results

### 3.1 Co-localized viral expression of GCaMP8s and ChRmine in DRG neurons

To validate successful co-expression of GCaMP8s and ChRmine in DRG neurons, injected DRG tissue was optically cleared and immunohistochemically stained, then imaged using confocal microscopy (Fig. 1). Fluorescent labeling for both GCaMP8s (green) and ChRmine (red) were observed across imaging depths over 125µm (Supplemental Figure 3), indicating expression throughout the majority of the ganglion, which is typically around 1mm in diameter with an approximate depth of 200-250 µm. Observationally, GCaMP8s appears to be expressed in approximately double the number of neurons as ChRmine. Co-localization of red and green channels was observed in subsets of neurons, consistent with the co-expression of GCaMP8s and ChRmine required for bidirectional optical interfacing. Co-localized expression was observed throughout the imaged volume of the DRG, supporting the feasibility of targeting neurons at multiple depths. Viral-expressed GCaMP8s functionality was confirmed through electrical stimulation techniques. DRGs were placed into mouse saline in a custom bath chamber and electrically stimulated (80 Hz, 5ms pulse, 20V, 1s duration). Stimulation resulted in robust calcium transient responses across multiple DRG neurons (Supplemental Figure 4), validating functional GCaMP8s activity.

**Figure 1:**
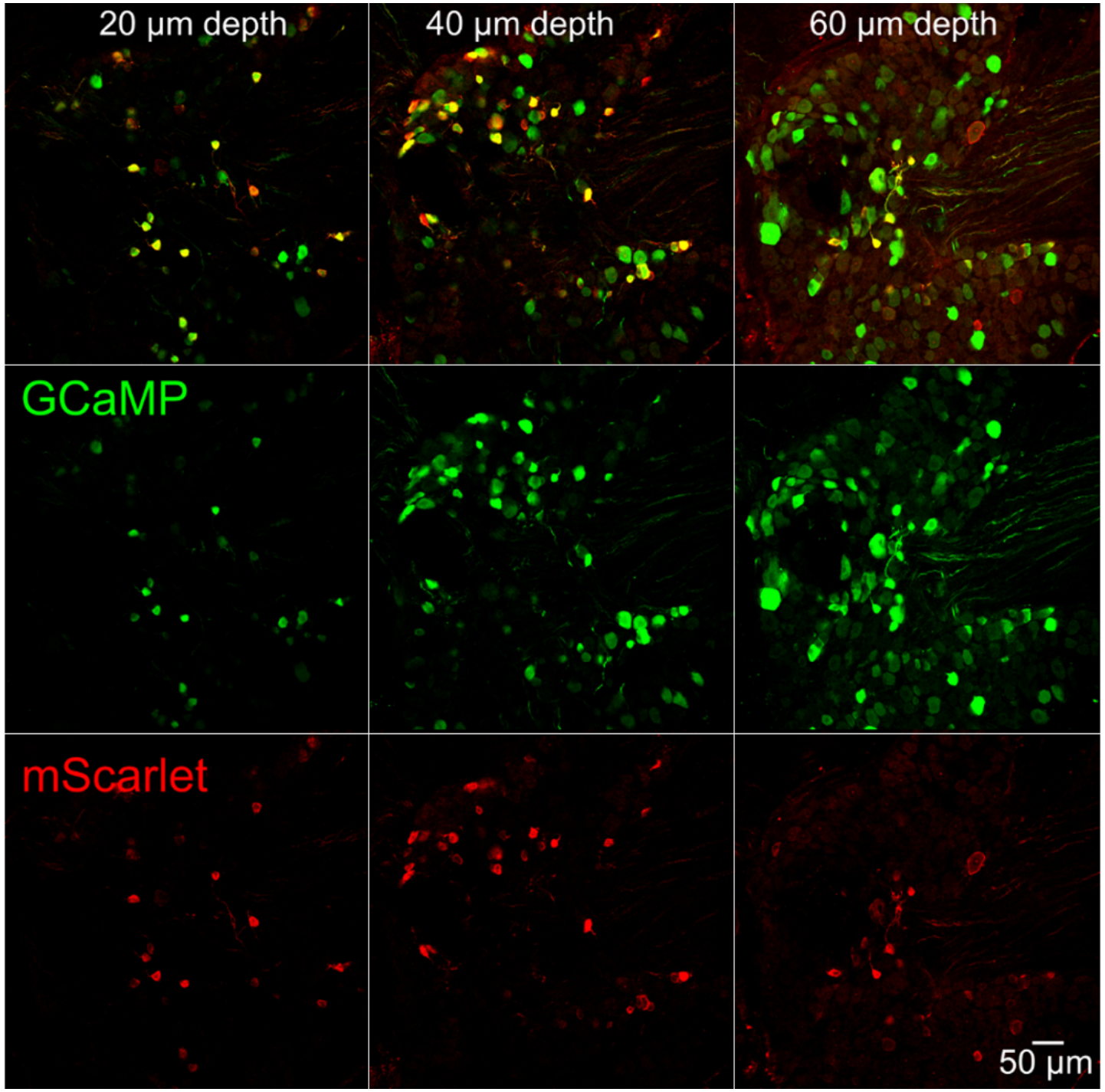
Confocal imaging of cleared dorsal root ganglion tissue showing opsin and calcium indicator expression across depth. Maximum intensity projections at increasing imaging depths (20, 40, and 60 μm) from optically cleared DRG tissue. Top row: merged channels; middle row: GCaMP fluorescence (green); bottom row: mScarlet fluorescence (red). GCaMP labels neuronal populations used for functional imaging, while mScarlet reports opsin expression. Co-localization of signals is observed across multiple cells throughout the imaged volume, demonstrating expression of both reporter and actuator in DRG neurons. Scale bar: 50 μm.

### 3.2 Cell-resolved two-photon optogenetic photostimulation and recording in the dorsal root ganglion

To evaluate whether cell-resolved bidirectional optical control can be achieved in the dorsal root ganglion (DRG), we performed two-photon calcium imaging in combination with holographic two-photon photostimulation in an ex vivo preparation. Targeted neurons were identified within the imaging field of view and selected for photostimulation (Fig. 2a,e). Photostimulation of individual neurons elicited robust and reproducible calcium responses in the targeted cell, while neighboring non-targeted neurons exhibited minimal responses (Fig. 2b,f). When all neurons were stimulated simultaneously, responses were observed across some of the ROIs with a lower peak ΔF/F response than for individual stimulation, most likely due to the reduction in power in per ROI as the total power illuminating the sample stayed constant in the experiment. To quantify our ability to target individual cells, we constructed a cross-stimulation matrix comparing the peak ΔF/F response of each ROI during stimulation of individual neurons (Fig. 2c,g). Responses were strongly localized to the stimulated neuron, with minimal off-target activation, demonstrating stimulation at cellular spatial resolution. The greater off-target responses in Fig. 2c compared to Fig. 2g likely reflects the shorter delay between sequential stimulation pulses, combined with the relatively slow decay of GCaMP8s transients, leading to residual fluorescence from earlier stimuli contributing to subsequent responses. Spatial selectivity was further evaluated by quantifying peak ΔF/F responses as a function of distance from the stimulated neuron (Fig. 2d,h). Responses decreased rapidly with increasing distance, confirming that activation was spatially confined.

**Figure 2:**
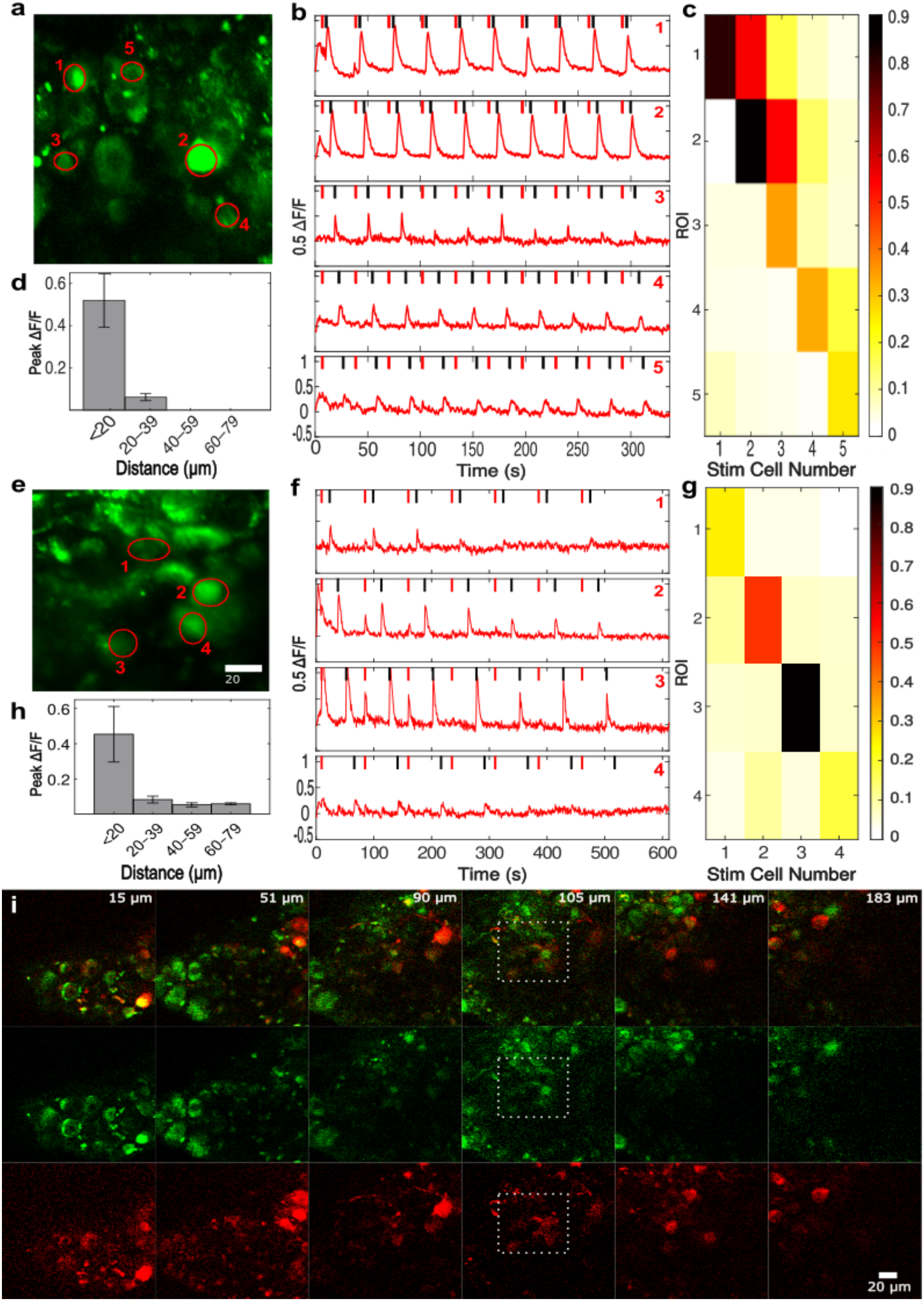
Cell-specific bidirectional two-photon all-optical electrophysiology in the dorsal root ganglion. (a,e) Two-photon fluorescence images of ex vivo DRG fields from two separate animals, with five (a) and four (e) targeted neurons (ROIs, red outlines), respectively. (b,f) Representative calcium traces (ΔF/F) from the ROIs during holographic photostimulation. Red tick marks indicate global stimulation of all ROIs, while black tick marks indicate targeted stimulation of individual ROIs. Targeted neurons exhibit robust, stimulus-locked responses, while non-targeted responses are minimal. During global stimulation, total power is distributed across all ROIs, resulting in reduced stimulation power per neuron. (c,g) Cross-stimulation matrix showing the maximum ΔF/F response for each ROI during stimulation of ROIs 1-5 (c) and 1–4 (g). Strong responses are localized to the stimulated neuron, demonstrating cell-specific activation. (d,h) Peak ΔF/F response as a function of distance from the targeted neuron, showing rapid spatial decay of activation and confirming localized stimulation. (i) Two-color z-stack imaging of the same field of view at increasing depths (15–183 μm). Green: calcium indicator; red: opsin expression. Dotted boxes indicate the imaging plane (e-h) used for stimulation and recording (∼105 μm depth). Scale bar: 20 μm. Photostimulation was performed using holographic two-photon excitation at 1030 nm, delivering 5 ms pulses at 3.4 Hz for a total of 6 pulses, with average laser powers of 5– 20 mW at the sample.

Consistent with prior studies, stimulation-associated artifacts were observed in the imaging signal during holographic photostimulation (Supplemental Figure 5a). These effects were temporally confined to the stimulus and spatially confined to the top of the imaging frame, and we did not observe an effect on the peak ΔF/F quantification. No artifact-specific or separate frame-by-frame assessment was performed. In this work, we used the red-shifted opsin, ChRmine, which provided robust expression and reliable stimulation in the DRG, although it is known to exhibit crosstalk due to a small amount of ChRmine absorption at 920 nm excitation (Supplemental Figure 5b). Crosstalk leads to a small increase in GCaMP8s fluorescence at the start of the imaging trial. However, were able to distinguish photostimulated calcium responses over crosstalk due to the larger response and specific timing of the targeted responses.

### 3.3 Comparison of optical and electrical stimulation

To compare optical and electrical activation, DRG neurons were stimulated using bath electrodes [80 Hz, 5ms pulse, 20V, 1s duration]. Electrical stimulation elicited responses in a broad subset of neurons, demonstrating its systemic effects. Conversely, optical stimulation was capable of independently activating individual targeted neurons, highlighting the spatial precision of 2P holographic optogenetics.

## 4 Discussion

In this work, we demonstrate cell-resolved, two-photon optogenetic photostimulation and recording in the dorsal root ganglion using an ex vivo preparation. By applying two-photon imaging and holographic photostimulation methodologies to the DRG, we extend bidirectional optical interfacing—previously confined to central nervous system preparations—to a key structure in the peripheral nervous system. This capability enables direct, causal interrogation of identified sensory neurons while simultaneously monitoring population-level activity, representing an important expansion of the neurophotonics toolkit for studying peripheral sensory processing.

Power-response characteristics for two-photon optogenetic stimulation of ChRmine have been well characterized by our group and others (12, 13). The maximum attainable depth in tissue for optogenetic stimulation depends on light scattering properties of the specific tissue. Increasing depth requires an increase in total power to maintain the same photon energy at the focus of the photostimulation beam, which scales as *P* = *P*_0_ * *e*^−*μ*\**z*^, where P_0_ is the total incident power, µ is the effective scattering coefficient, and z is the imaging depth. Ultimately, the maximum depth is limited by the maximum power before thermal damage occurs, which has been reported for brain tissue to be 250 mW (14).

The experiments presented here were performed in an ex vivo DRG preparation, which provided stable optical access and precise control over stimulation and imaging parameters. While this preparation does not capture the full physiological context of the intact animal, robust methodologies for in vivo DRG calcium imaging have already been established, including surgical exposure, stabilization, and motion mitigation strategies (6, 7). Importantly, the bidirectional optical control demonstrated in this study is independent of the specific preparation and, in principle, can be integrated with existing in vivo DRG imaging approaches. Such integration would enable causal interrogation of sensory circuits in vivo by combining established DRG imaging paradigms with cell-specific optical manipulation.

A practical consideration for extending bidirectional all-optical interface methods to peripheral sensory structures is the reliability of opsin expression. In our experience, genetically encoded calcium indicators exhibited consistent expression in DRG neurons, whereas expression of opsins was more variable. In this study, ChRmine was used as the opsin and enabled functional stimulation in the DRG; however, bidirectional optical control was observed in only a subset of preparations. This variability is likely attributable to differences in opsin expression rather than limitations of the optical interface itself. These observations are consistent with ongoing challenges in targeting peripheral sensory neurons with optogenetics and highlight the importance of continued development of viral vectors, promoters, and opsin variants optimized for peripheral expression. Experimental factors such as viral titer, timing of injection relative to animal age, and host immune response may further influence expression and represent important areas for future optimization (15). In addition, alternative opsins with more favorable two-photon excitation and reduced crosstalk, as well as improvements in vector design and the development of transgenic models, may provide more reliable and consistent actuator expression.

Beyond acute preparations, bidirectional optical interfacing of the DRG may enable new experimental paradigms in which sensory processing is probed through targeted perturbation of defined neuronal subsets. When combined with emerging approaches (13, 16) for chronic optical access and awake imaging, such capabilities would support studies of sensory encoding, plasticity, and state-dependent modulation at the level of primary sensory neurons. While these applications remain future directions, the present work establishes the optical feasibility required to pursue them.

In summary, this study demonstrates the first application of two-photon holography for optogenetic photostimulation of individual neurons combined with two-photon imaging of neural activity in the dorsal root ganglion. By extending established two-photon cell-targeted bidirectional methodologies to a peripheral sensory structure, this work establishes the feasibility of causal optical interrogation in the DRG and provides a basis for future studies in vivo.

## Code and Data Availability

The data and code developed in this work will be made available upon publication.

## Acknowledgments

Funded in part by NIH NINDS R01NS118188(Weir, Caldwell, Gibson) and The Department of Veterans Affairs, Rehabilitation Research and Development Service administered through the VA Eastern Colorado Health Care System – Rocky Mountain Regional VAMC.

A special thanks to Katie Boncella for her excellent support and management of the mouse colonies used in this work.

