## Supplemental Material 1 for "Two-photon bidirectional optogenetic stimulation and recording at cellular resolution in the dorsal root ganglion"

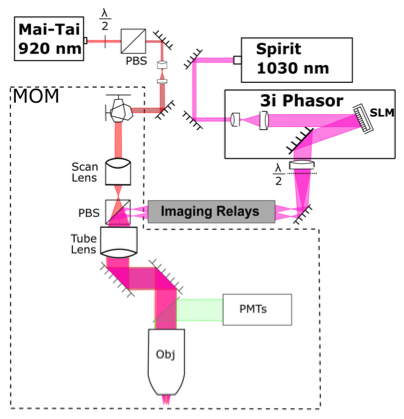

**Supplemental Figure 1: Schematic of two-photon microscope with holographic photostimulation.** Two-photon imaging was performed using an upright Sutter Movable Objective Microscope (MOM) using a Mai Tai Ti:sapphire laser tuned to 920 nm. Photostimulation was performed using a Spirit 1030 nm pulsed laser introduced into the beam path with a polarizing beam splitter (PBS) between the scan lens and tube lens. Holography was provided by a commercial system (Phasor, Intelligent Imaging Innovations (3i)) using a spatial light modulator image relayed by a series of lenses to the back aperture of the objective lens (Obj). Abbreviations: PBS: polarizing beam splitter; PMT: photomultiplier tubes; Obj: objective lens; SLM: spatial light modulator; MOM: movable objective microscope.

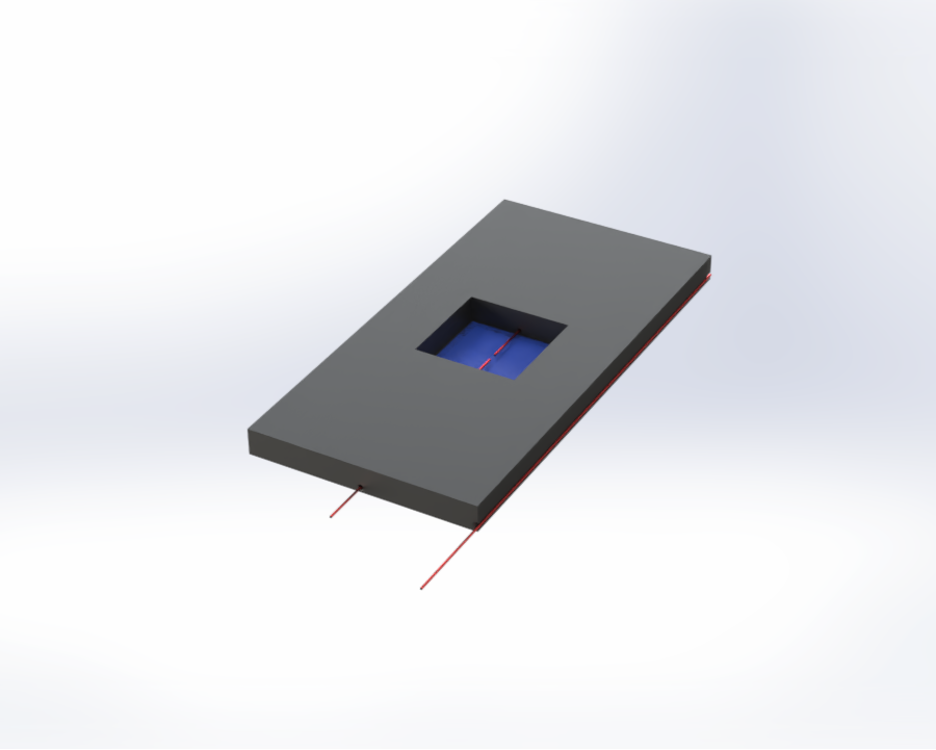

**Supplemental Figure 2: 3D rendering of custom electrophysiology plate.** The base plate was 3D-printed, including a shelf to mount 22 $\times$ 22mm microscope coverslip and holes to route silver electrode wire. Horizontal space between electrode contacts is ~500µm. Ex vivo dorsal root ganglion (DRG) is positioned spanning electrode contacts and secured using a tissue harp. Bath is filled with mouse saline; DRG cell bodies are located optically, and electrical stimulus is applied.

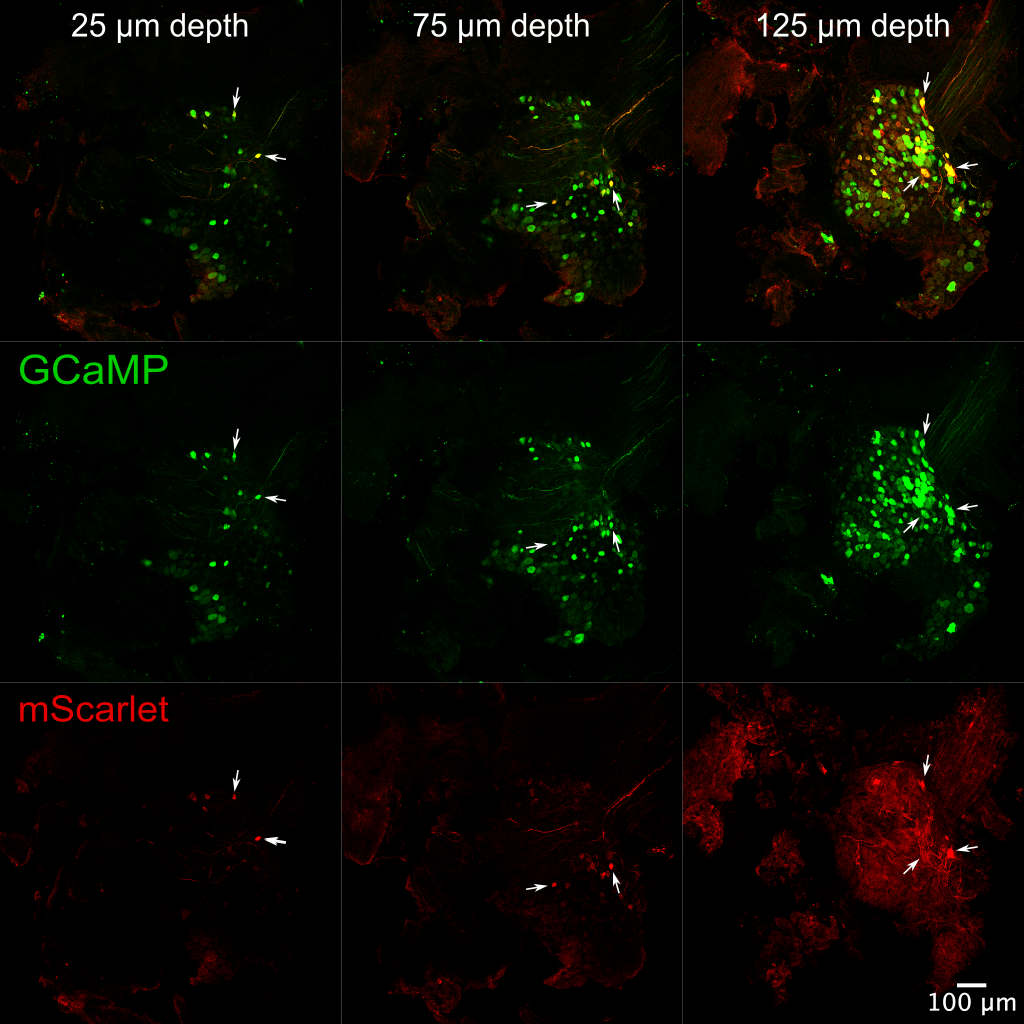

**Supplemental Figure 3:** **Confocal imaging of cleared dorsal root ganglion tissue.** Virally injected opsin and calcium indicators are expressed throughout imaged volume. Maximum intensity projections at increasing imaging depths (25, 75, and 125 μm) from optically cleared DRG tissue. Top row: merged channels; middle row: GCaMP fluorescence (green); bottom row: mScarlet fluorescence (red). Arrows demonstrate neurons with colocalized expression of both GCaMP and opsin.

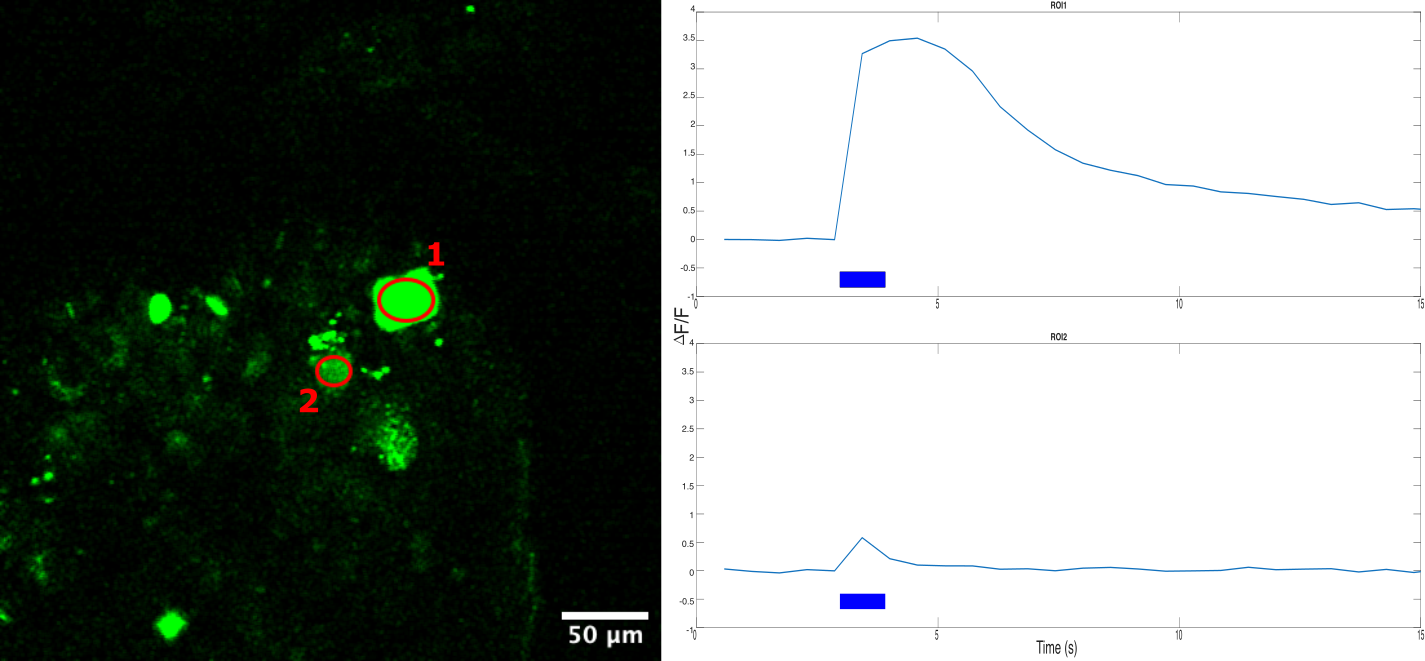

**Supplemental Figure 4: Electrically evoked GCaMP transients in DRG neurons.** GCaMP activity was recorded from multiple DRG neurons following electrical stimulation (Blue bar, 80 Hz, 5ms pulse, 20V, 1s).

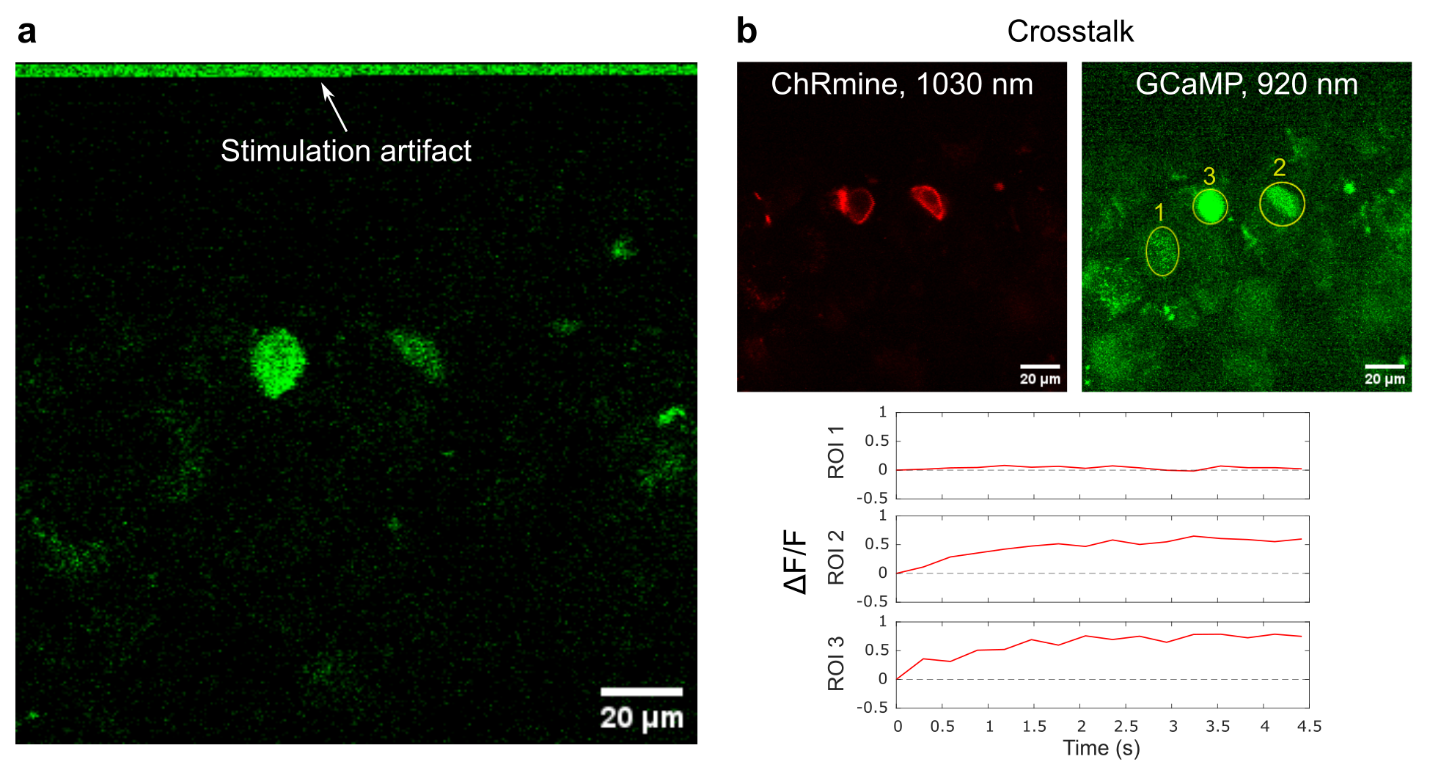

**Supplemental Figure 5: Example of 2P Photostimulation Artifact and Crosstalk.** (a) Single image frame from a DRG calcium trace at 920 nm showing an artifactual band of high intensity pixels from photostimulation. Photostimulation was timed to the frame trigger, so this band appeared at the top of all frames where photostimulation occurred. The vertical width of the band is dictated by the photostimulation duration (5 ms). (b) Maximum intensity projection images of ChRmine (imaged at 1030 nm) and GCaMP (imaged at 920 nm) timelapses. Calcium traces from the labeled ROIs show that the imaging laser (920 nm) alone can induce a small increase in fluorescence at the start of the imaging in optically active, ChRmine-expressing cells independent of photostimulation at 1030 nm.
